# Nutritional geodesics and the costs of feeding in imbalanced diets

**DOI:** 10.64898/2026.12.16.774595

**Authors:** Juliano Morimoto, Pedro Conceição

## Abstract

Nutrients often have non-linear effects on fitness expression, creating challenges for accurately estimating the costs of feeding in imbalanced diets across curved nutritional landscapes. These challenges become particularly important when comparing nutritional trade-offs among multiple fitness traits, each shaped by distinct nutrient requirements and geometries. Here, we apply geodesics to nutritional ecology to estimate both absolute and trait-relative nutritional costs across non-linear performance landscapes. Using high-resolution nutritional landscapes generated under the Geometric Framework for Nutrition (GFN), we show that nutritional geodesics provide intrinsic, geometry-aware estimates of distances between diet compositions while accounting for the full linear and non-linear effects of nutrient intake on trait expression. We then integrate these geodesic distances into area-based measures of nutritional costs and develop a method for inferring which traits organisms are most likely to prioritize when self-selecting diets. We then combined sensitivity analyses and empirical datasets to show that divergence between geodesic and Euclidean estimates increases with landscape curvature and nutritional separation between diets, such as under strong nutritional trade-offs among trait optima. Nutritional geodesics establish a quantitative framework for understanding accessibility, constraints, and movement across nutritional space, providing new opportunities to investigate nutritional decision-making and multidimensional nutritional trade-offs in biological systems.

## Introduction

When fitness traits are expressed at different life-stages or sequentially, organisms can balance their nutrition to maximise all traits simultaneously. More commonly, however, multiple traits are continuously and jointly expressed, such that no single diet maximises all of them — a phenomenon known as nutritional trade-offs (Fanson et al., 2009; Lee et al., 2008; Maklakov et al., 2008; Morimoto & Lihoreau, 2020; Simpson & Raubenheimer, 2012). Under these conditions, any diet an organism selects incurs costs: by favouring one trait, others are necessarily sub-optimised (Morimoto & Lihoreau, 2019; Stearns, 1989; Vaudo et al., 2024). Consequently, organisms that are free to select their own diets typically consume nutrient mixtures that maximise one or a few traits at the expense of others, or settle on an intermediate mixture that minimises the aggregate costs of sub-optimal expression across traits (Morimoto & Lihoreau, 2019; Rapkin et al., 2018; Raubenheimer & Simpson, 1993; Simpson & Raubenheimer, 1993). Despite their fundamental importance for interpreting nutritional decisions and physiological responses to diet, the costs of such nutritional trade-offs — and how they relate to fitness trait expression — remain poorly understood. This gap limits our ability to explain the causes and consequences of nutritional decisions, and ultimately the physiological and behavioural adaptations that different diets may drive.

The field of nutritional ecology has accepted that different diets have linear and non-linear fitness costs, but such costs have often been demonstrated in quantitative unidimensional work (e.g., in the context of preference-performance hypothesis Gripenberg et al., 2010; Schneider et al., 2025) or qualitatively argued but not directly quantified in multidimensional work (e.g., Fanson et al., 2009; Lee et al., 2008; Maklakov et al., 2008; Mokkapati et al., 2025; Morimoto & Lihoreau, 2019; Vaudo et al., 2024; Zanco et al., 2025, and references therein). In this context, the Geometric Framework for nutrition (GFN) has emerged as a powerful experimental framework for high-dimensional nutrition studies that generate high-resolution maps (“performance landscapes”) from which nutritional cost estimates could be calculated with unprecedented information (Raubenheimer & Simpson, 1993; Simpson & Raubenheimer, 1993). Performance landscapes are often interpreted primarily through their peaks, optima, or gradients, yet landscapes also contain intrinsic geometric structure that carries biologically meaningful information (Morimoto et al., 2022a). Curvature, topology, and surface ruggedness determine how organisms can move through phenotype or nutrient space, how rapidly performance changes across dietary environments, and how constrained transitions between alternative states become. Consequently, performance landscapes are not only visual tools but high-resolution geometric representations of biological accessibility and constraint. For example, two landscapes may exhibit similar optima or comparable fitness values while differing substantially in their geometry, leading to fundamentally different costs of deviation, navigability, and nutritional trade-offs. Many studies have shown that performance landscapes can be strongly modulated by non-linear effects of nutrients (e.g., Broeckx et al., 2025; Bunning et al., 2015; Chandler et al., 1967; Fanson et al., 2012, 2009; Lee et al., 2008; Maklakov et al., 2008; Morimoto & Wigby, 2016; Pascacio-Villafán et al., 2022; Ponton et al., 2020; Rapkin et al., 2018; Simpson et al., 2004, and others). As a result, estimating distances while accounting for intrinsic performance landscape geometry is a necessary step toward quantifying how organisms experience and navigate complex nutritional environments. Therefore, understanding and computing minimal curves between points on a landscape (i.e., geodesics) is a valuable information towards a better representation of costs deviations and nutritional trade-offs. However, the applications of the GFN have not been accompanied by the developments of analytical models tailored to quantify nutritional costs in performance landscapes with different geometries and across traits and species. Without such models, our understanding of decision-making in foraging contexts will remain incomplete and the true costs of navigating nutritional trade-offs will remain underappreciated.

To address this gap, we developed a novel application of *geodesics* in biology. A geodesic is a curve that represents the shortest path between two points in a surface. In a flat surface, the shortest path is simply a straight line, but it is not the case for surfaces with non zero curvature ((Figure 1b). Specifically, we formalized the concept of geodesics within the GFN (‘nutritional geodesics’) which enables us to calculate the shortest local path between two diet mixtures while considering the geometry of performance landscapes. Once the nutritional geodesic is defined by the geodesic equations, a system of ordinary differential equations (ODEs), and computed numerically, we then use line integrals to quantify the area between nutritional geodesics as a geometry-aware measure of nutritional costs. These estimates of cost can be absolute or relative to other traits, both of which providing valuable information to uncover how organisms navigate dietary decisions when facing nutritional trade-offs. We validate our approach with a sensitivity analysis, from which recommendations for the use of nutritional geodesics were derived. Moreover, we demonstrated the applications of nutritional geodesics with two landmark empirical data (i.e., Fanson et al., 2009; Lee et al., 2008) and show how these concepts can be used and interpreted for empirical GFN datasets with multiple traits. Our framework assumes that the underlying landscape is parametrized by a polynomial, enabling explicit geodesic estimation via ordinary differential equations. However, this assumption constitutes a limitation to our current framework, as the computational cost becomes largely unfeasible as landscape complexity and dimensionality increase. Geodesics have been used in biology, including to characterize the phylogenetic landscape (Khodaei et al., 2023a), understand morphological evolution (Bhamidipati et al., 2021), tree-like structure (Ganguly et al., 2025; Khodaei et al., 2023b), microarrays in molecular biology (Nilsson et al., 2004) and connectivity (Davis et al., 2018; Gimenez, 2019). The novel application of geodesics proposed here opens new avenues of research in nutritional ecology to better understand how organisms navigate complex tasks and competing nutritional demands to achieve fitness.

**Figure 1:**
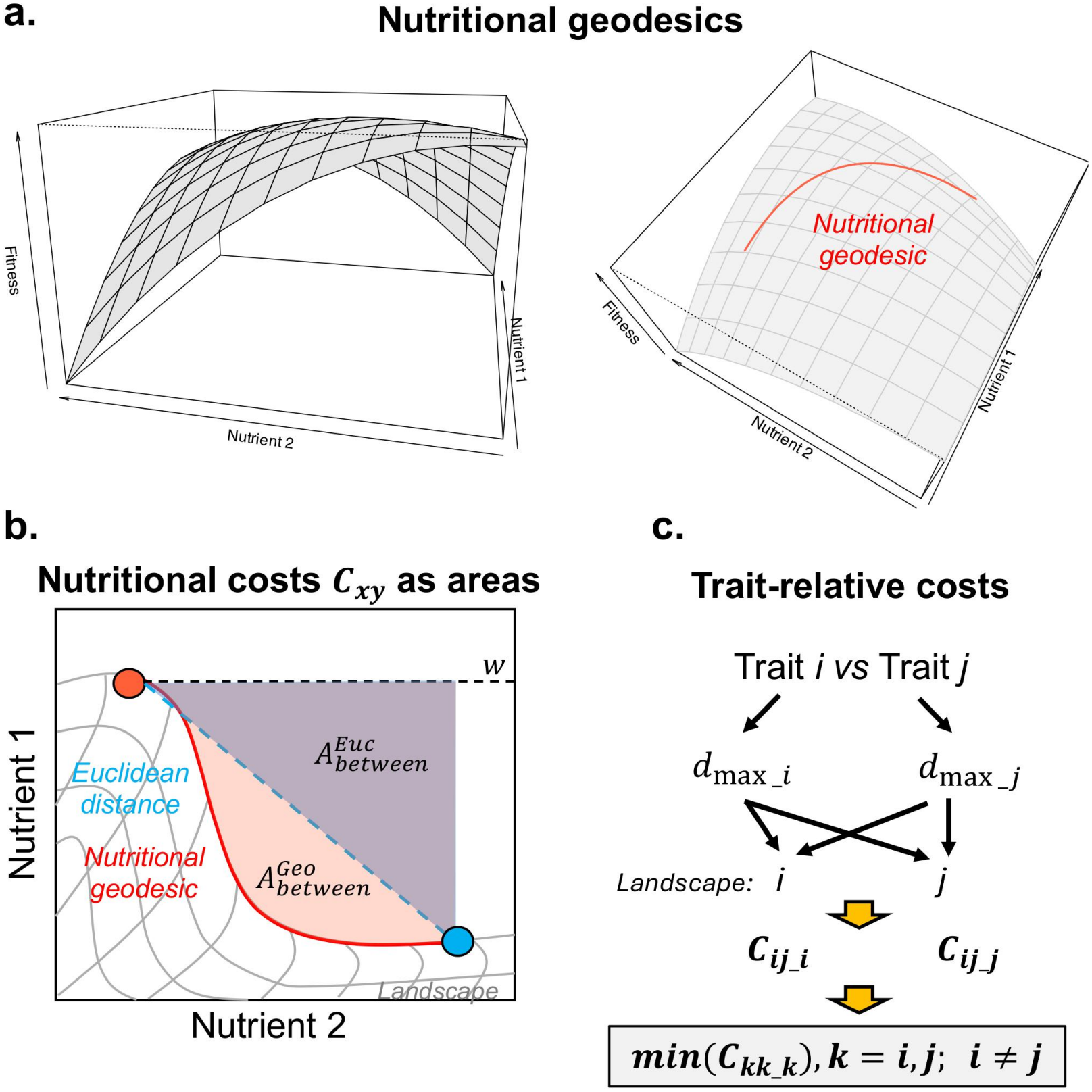
(a) Example of a 3D performance landscape mapping “fitness” (z-axis) onto the nutrient space composed of two nutrients (Nutrient 1 and 2). The nutritional geodesic is the curve with shortest path on this performance landscape (red line). (b) Absolute nutritional costs *C*_*xy*_ associated with feeding in an imbalanced diet, estimated as the area *A*_*between*_. Note that the estimates of *A*_*between*_ depend on the metric used (geodesic vs Euclidean). (c) Trait-relative costs for *i, j*.

## Materials and Methods

### The model rationale

The fundamental idea underlying this model is that different fitness traits have different nutrient mixtures that maximizes them and, when balancing their nutrient intake, organisms need to account for the costs associated with lower fitness trait expression across nutrient mixtures. The reduction in fitness trait expression as organisms feed on imbalanced diets (i.e., nutrient mixtures that do not maximize that trait) is determined by the geometry of an underlying “terrain” which is determined by the performance landscapes of fitness trait. The performance landscape for that fitness trait can be smooth (flat) or rugged (non-linear, with curvature) which in turn determines the extent of the nutritional costs from feeding in imbalanced diets.

More specifically, the strength of the nutritional trade-off between two traits *i* and *j* (e.g., lifespan and reproduction) can be defined as the sub-optimal expression of one trait *i* below its maximum due to organism’s self-selection of diet mixtures that maximizes expression of the other trait *j*. Thus, the costs of such nutritional trade-offs are the reduction in the expression of trait *i* below its maximum when organisms feed on diets that maximize the expression of trait *j*. Recent GFN studies found evidence of nutritional trade-offs within and between species across multiple traits, highlighting the ubiquity of nutritional trade-offs (e.g., Lee et al., 2008; Maklakov et al., 2008; Morimoto, 2025, 2024; Morimoto & Lihoreau, 2019; Pascacio-Villafán et al., 2022; Ponton et al., 2011; Rodrigues et al., 2015; Simpson & Raubenheimer, 1995; Simpson & Raubenheimer, 2012; Zanco et al., 2025, and references therein). A clear example is the landmark paper by Lee et al. (2008) in female *D. melanogaster*. When given a choice among diets varying in protein and carbohydrate ratios (PC ratios), females *D. melanogaster* self-selected diets with PC ratios that maximized lifetime egg production. This self-selected PC ratio was far from optimal for lifespan and therefore, led to a “lifespan cost” (e.g., Bruce et al., 2013; Lee et al., 2008). An analogous scenario is when organisms self-select a nutrient mixture that is intermediate to those maximizing a range of traits *i*_1_, …*i*_*n*_. In this case, the nutritional costs represent the sum of the loss associated with sub-optimal expression of traits *i*_1_, …*i*_*n*_. Males of some (but not all) insect species appear to experience such costs in relation to traits involved in pre- and post-copulatory sexual selection (see e.g., Bunning et al., 2015; Maklakov et al., 2008; Morimoto & Wigby, 2016). Similarly, studies in microbiome composition also indirectly suggest that self-selected diets cannot maximize the abundance and richness of all beneficial microbe strains, leading to similar nutritional trade-off costs (e.g., Ng et al., 2018, 2019).

Until recently, we could empirically infer how much lower the expression of a given trait *i* was when animals fed on diets *d*_1_ or *d*_2_ (“relative costs”), but we could not infer the *real* (“absolute”) costs of nutritional trade-offs by comparing *d*_1_ or *d*_2_ with a diet that maximized trait *i* (i.e.,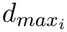) because experiments were conducted varying one-nutrient-at-a-time. This changed when the GFN became gold-standard in experimental studies in nutritional ecology because it generates performance landscapes for the expression of trait *i and* the self-selected nutrient mixtures that organisms seek to eat and ensure maintenance and growth (aka. ‘targets’) (Simpson & Raubenheimer, 2012). Thus, when combined with recent analytical methods, the GFN allows for the costs of nutritional trade-offs to be estimated, as we can now compare 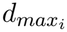 of trait *i* with the self-selected diets *d*_*ss*_ of the preferred trait. The GFN also allows for trait-relative costs to be estimated when the diets that maximize two traits are compared (i.e., 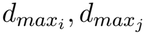 for traits *i, j*).

However, the GFN has historically assumed that distances between diets is Euclidean (e.g., Cheng et al., 2008; Raubenheimer & Simpson, 1993; Simpson & Raubenheimer, 1997). Indeed, multiple analytical models have been developed based on this principle (Cheng et al., 2008; Morimoto, 2023, e.g.,). This implicitly assumes that trait expression in performance landscapes is linear, that is, performance landscapes are flat, even though the GFN explicitly assumes and tests non-linearity when constructing performance landscapes (Simpson et al., 2004). Empirical work using the GFN suggests that this linearity assumption is often violated and many traits represent non-linear responses to diet mixtures (see e.g., Arganda et al., 2017; Bunning et al., 2015; Fanson et al., 2012, 2009; Kutz et al., 2019; Lee et al., 2008; Maklakov et al., 2008; Morimoto & Wigby, 2016; Rapkin et al., 2018; Zanco et al., 2025). Thus, it is contradictory that the GFN builds high-resolution, non-linear performance landscapes and then overlooks such geometry in favour of linearity when estimating distances between diets. A potential reason for assuming linearity and, consequently, Euclidean distances is practical: the shortest distance between two points in a (flat) plane is a straight line. Consequently, the distance between two diets can be calculated using the Pythagoras theorem which is conceptually and computationally simple. Another reason is that computing distances considering the geometry of a landscape is non-trivial, and requires the mathematical machinery not commonly found in the ecologists’ toolkit. However, to properly quantify the nutritional costs of nutritional trade-offs in rugged performance landscapes, we must have analytical models that are geometrically aware of the curvature of the underlying terrain.

### Performance landscape parametrization

Let *x, y* represent the intake or quantity of protein and carbohydrates, respectively. Let *z*_*i*_ be the value *z* of the life history trait *i* for each pair *x, y* (i.e., for each diet mixture with *x, y*). A parametric performance landscape *γ*(*x, y*) can be constructed Chandler and Cragle (as shown in 1962), Morimoto et al. (2022a), and Simpson et al. (2004) as:

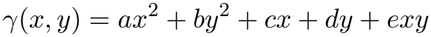

This parametrization can be easily obtained from experimental data because the coefficients *a, b, c, d, e* are extracted from a regression with linear and quadratic effects of *x, y* and their first-order interaction, respectively.

We can obtain the gradient ∇*γ*(*x, y*) of the performance landscape and its directional vectors 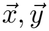 as shown in Morimoto et al. (2022a):

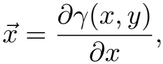

and

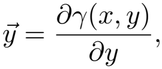

Using the directional vectors, we obtain the *induced metric g*_*ij*_ as:

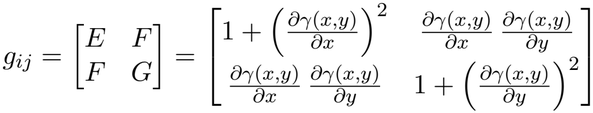

that is, *g*_*ij*_ = *δ*_*ij*_ + *γ*_*i*_*γ*_*j*_, where *γ*_1_ = *∂γ*/*∂x, γ*_2_ = *∂γ*/*∂y* and *δ*_*ij*_ is the Kronecker delta.

*g*_*ij*_ describes how distances are measured on the surface and describes how the surface bends and affects the motion onto the surface. For performance landscapes, the metric *g*_*ij*_ describes how the landscape mapping the trait onto different diets mixtures, and we use this information to calculate the *nutritional geodesics* (Figure 1a).

### Nutritional geodesics

A *geodesic* is the shortest local path between two points on a surface. More formally, it is a curve that locally minimizes distance or, equivalently, has zero covariant acceleration (that is, the curve moves as straight as possible on the surface). In our context, the surface is the performance landscape, and our goal is to calculate the *nutritional geodesic* connecting two points on this landscape (i.e., two diets differing in their nutrient mixture (*x, y*)).

Under the fundamental assumption that performance landscapes capture biologically meaningful responses to diet mixtures, estimating geodesics provides a more accurate representation of distances between diets and the physiological or life-history costs associated with consuming imbalanced diets. This is because computing the geodesics yields the curve that is realizable on the underlying surface. Mathematically, a geodesic on a surface parameterized by coordinates (*x*(*t*), *y*(*t*)) satisfies the system of second-order ordinary differential equations:

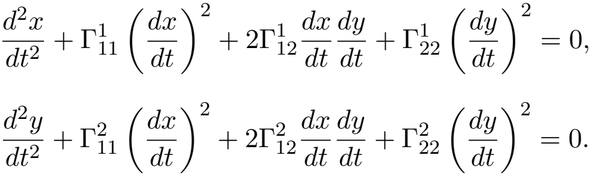

Here, 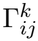 are the Christoffel symbols associated with the metric *g*_*ij*_ induced by the surface. The quantities 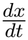 and 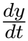 represent the components of velocity along the surface, while 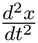 and 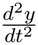 represent the components of acceleration. Because the performance landscape is the graph of the function *γ*(*x, y*) (a Monge patch), the Christoffel symbols 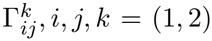 take the compact form

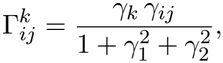

where *γ*_*k*_ and *γ*_*ij*_ are the first and second partial derivatives of *γ*(*x, y*) (for the quadratic landscape, *γ*_11_ = 2*a, γ*_12_ = *e* and *γ*_22_ = 2*b*). The full expressions are given in Appendix I. For a deeper mathematical introduction to Christoffel symbols, we refer to (Do Carmo, 2016).

To solve the geodesic equations numerically, we rewrite the above as a first-order system by introducing velocities 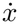 and 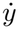:

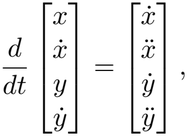

where the accelerations 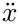 and 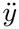 are given by the right-hand sides of the geodesic equations above. This formulation allows the system to be integrated using standard numerical ODE solvers, yielding the geodesic path across the performance landscape. Geodesics are also the curves that minimise the energy (the integrated squared speed on the surface) between two fixed endpoints. They can therefore be computed equivalently by direct minimisation, which is the numerical route we used (details below).

### Sensitivity analysis across landscape curvature gradients

We conducted a sensitivity analysis to ascertain how performance landscape curvature influences the divergence between geodesic and Euclidean distances using a series of synthetic quadratic nutritional landscapes defined as:

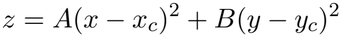

where *x* and *y* represent nutrient coordinates, *x*_*c*_ = *y*_*c*_ = 5 defines the centre of the landscape (arbitrarily selected for the simulations), and the curvature parameters *A* and *B* control the magnitude and direction of curvature along each nutrient axis. Positive values generated convex (“bowl”) surfaces, negative values generated concave (“dome”) surfaces, opposite-sign combinations generated saddle landscapes (“saddle”), and cases where one coefficient equalled zero generated “one-dimensional” curvature. The special case *A* = *B* = 0 represented a flat landscape where the geodesic distance equals the euclidean distance.

Curvature parameters were varied systematically using the set:

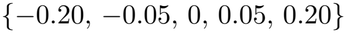

for *A* and *B* individually, resulting in 25 landscape combinations spanning multiple curvature strengths. For each landscape, geodesic trajectories were estimated numerically as described previously. Euclidean distances were calculated directly as straight-line distances between endpoints in nutrient space.

For completeness, we tested two endpoint scenarios were evaluated: (1) a “close points” scenario ((4.5, 4.5) → (5.5, 5.5)) and (2) a “far points” scenario ((2, 2) → (8, 8)). We also assessed numerical robustness by repeating each landscape–scenario combination 10 times using jittered initial paths for the optimisation, with the endpoints fixed. In total, the sensitivity analysis comprised 500 numerical geodesic estimations (25 landscapes × 2 endpoint scenarios × 10 optimisation replicates). For each replicate, we calculated the ratio between geodesic and Euclidean distances:

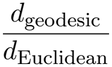

where values greater than 1 indicate that landscape curvature increases effective traversal distances relative to the equivalent Euclidean displacement. Note that this ratio compares a length measured on the surface with a length measured in the nutrient plane. It therefore exceeds 1 on any sloped surface, including a tilted plane without curvature, and reflects both the slope and the curvature of the landscape along the path.

### Nutritional costs

Once we find the nutritional geodesics, we can then quantify the nutritional costs *C*_*xy*_ of feeding in an imbalanced diet compared to the balanced (optimal) diet or another diet mixture of interest. In general, this can be computed as the line integral along the geodesic on the surface. Let *γ*(*x, y*) be a parameterized performance landscape and η(*t*) = (*x*(*t*), *y*(*t*)) be a geodesic connecting two points η(*t*) = (*x*(*t*), *y*(*t*)), *t* ∈ [0, *T*] on this surface. The area under the geodesic η(*t*) can be calculated as the line integral:

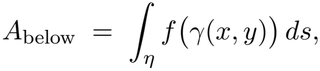

As we have discrete datasets, we can approximate this integral to a sum, which makes computations more efficient:

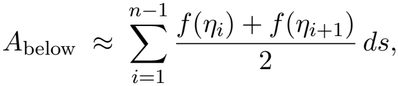

where η_*i*_ = η(*x*_*i*_, *y*_*i*_) and *ds* is the nutritional geodesic segment length determined by the chosen metric. The chosen metric *ds* is the arc-length element which may be taken with respect to the Riemannian metric *g*) or, in special cases, the traditional Euclidean metric. If *ds* takes Euclidean metric, then 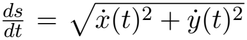. If *ds* takes the Riemannian metric *g*, then 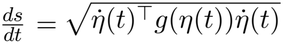. As we are primarily interested with non-flat surfaces, our examples have been calculated using the more general Riemannian metric. Throughout, we refer to estimates that use the planar arc-length element as ‘Euclidean’. For the simulated landscapes (Figure 2), the Euclidean cost was computed along the straight line between the two diets. For the empirical datasets (Figure 4 and Table 1), it was computed along the same projected geodesic path as the geodesic estimate, so that the two estimates differ only in the arc-length element. The function *f* determines whether the integral in *A*_below_ is signed or unsigned. That is,

**Figure 2:**
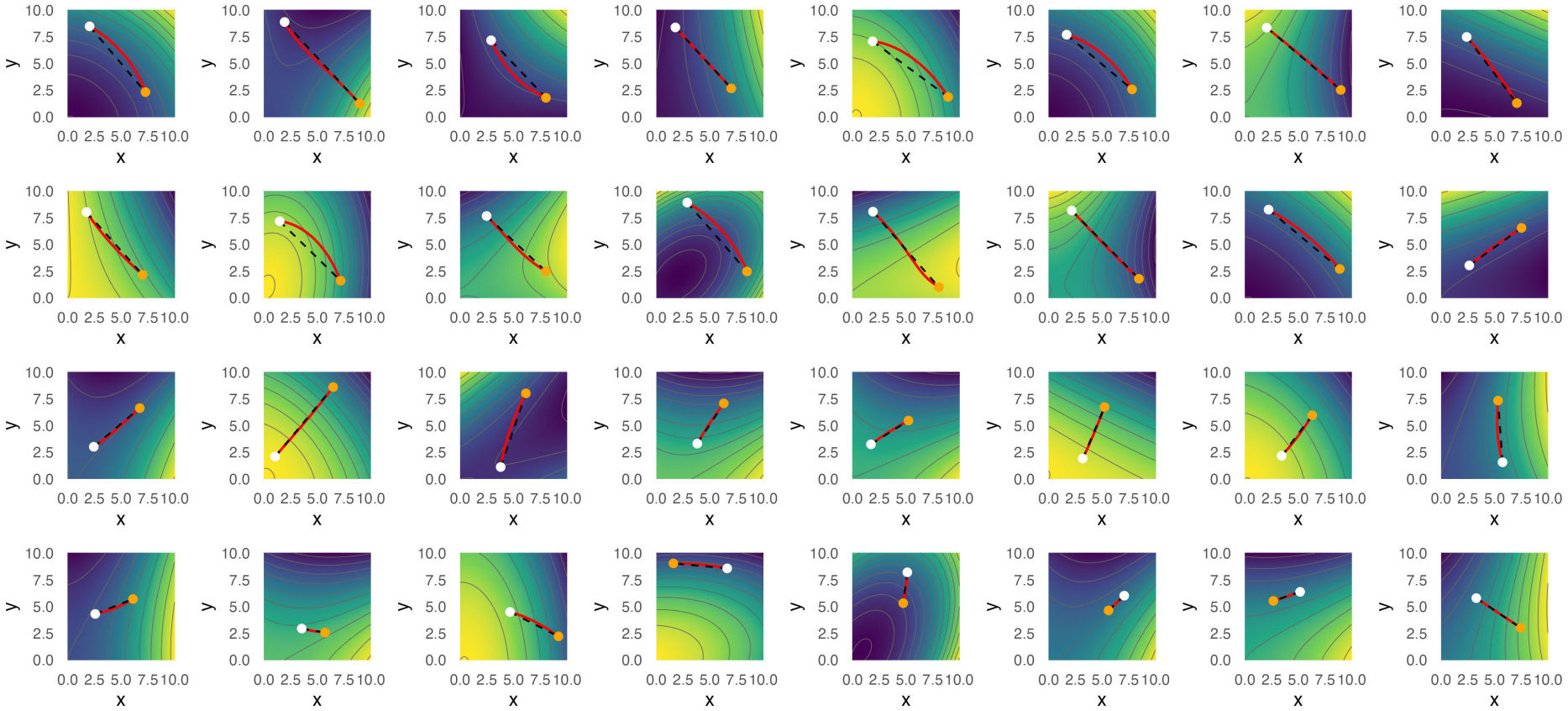
The 32 simulated performance landscapes with varying geometries from which we estimated the distance between two randomly selected arbitrary points onto the landscapes. Red solid lines represent the estimated nutritional geodesics while black dashed lines represent the straight line (Euclidean path) between the points.

**Table 1:** Trait-relative nutritional costs for *D. melanogaster* and *B. tryoni*. Pairwise trait comparison matrices showing trait-relative average cost ± standard deviation for each performance landscape–trait combination. Entries represent pairwise costs estimated using the performance landscape corresponding to the row trait. Geodesic: costs along the geodesics with the surface arc-length element. Euclidean: costs along the same paths with the planar arc-length element. Costs for *D. melanogaster* were divided by the mean of the row trait; *B. tryoni* traits were divided by their means before analysis.

| ***D. melanogaster*** |  |  |  |
| **Geodesic** |  |  |  |
|  | **Lifespan** | **Repr. rate** | **Lifetime eggs** |
|---|---|---|---|
| **Lifespan** | – | 0.32 ± 0.09 | 0.21 ± 0.08 |
| **Repr. rate** | 0.94 ± 0.19 | – | 0.05 ± 0.04 |
| **Lifetime eggs** | 0.34 ± 0.08 | 0.02 ± 0.02 | – |
| **Euclidean** |  |  |  |
|  | **Lifespan** | **Repr. rate** | **Lifetime eggs** |
| **Lifespan** | – | 0.07 ± 0.02 | 0.04 ± 0.02 |
| **Repr. rate** | 0.51 ± 0.12 | – | 0.04 ± 0.04 |
| **Lifetime eggs** | 0.02 ± 0.01 | 0.00 ± 0.00 | – |
| ***B. tryoni*** |  |  |  |
| **Geodesic** |  |  |  |
|  | **Lifespan** | **Repr. rate** | **Lifetime eggs** |
| **Lifespan** | – | 0.96 ± 0.15 | 0.86 ± 0.13 |
| **Repr. rate** | 0.72 ± 0.24 | – | 0.02 ± 0.02 |
| **Lifetime eggs** | 0.63 ± 0.20 | 0.01 ± 0.01 | – |
| **Euclidean** |  |  |  |
|  | **Lifespan** | **Repr. rate** | **Lifetime eggs** |
| **Lifespan** | – | 0.86 ± 0.14 | 0.78 ± 0.13 |
| **Repr. rate** | 0.38 ± 0.10 | – | 0.02 ± 0.01 |
| **Lifetime eggs** | 0.36 ± 0.09 | 0.01 ± 0.01 | – |

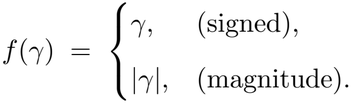

If *f* is signed, regions where *γ*(*x, y*) is negative will contribute negatively to *A*_below_, and regions where *γ*(*x, y*) is positive will contribute positively to the area calculation. As a result, *A*_below_ provides the net difference between regions where the performance landscape is above and below the baseline (*x, y*) plane. For most biological traits, signed and unsigned integrals will be the same since life-history traits can seldom have negative expression (unless by coercion or standardization). But if traits are normalised, then this can indeed happen, and our distinction becomes relevant. As such, calculating signed area under the nutritional geodesic can be useful in some instance. However, as a general rule, we are interested in the unsigned version of *f*(*γ*), as it measures the total absolute magnitude of the landscape “navigated” along the nutritional geodesic path, counting negative and positive regions equally. Note that when animals feed on two diet mixtures at or near the peak region in the performance landscape for a given trait, *A*_below_ will be high.

However, *A*_below_ does not quantify nutritional costs *C*_*xy*_. This is because the area under the geodesic curve does not quantify how much costs (in terms of trait expression value) organisms have “lost” by feeding in an imbalanced diet. To quantify *C*_*xy*_, let *w* denote a fixed height representing the performance level of the peak region (e.g., the maximum of the surface). We can then estimate the area in between the geodesic and the threshold *w* as:

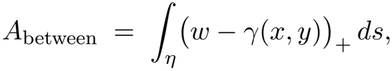

where (*w* − *γ*(*x, y*))_+_ := max{*w* − *γ*(*x, y*), 0}, which ensures that intervals where *γ* > *w* contribute zero area to the calculation. Note that we can define the threshold *w* at any intermediate level of the performance trait (i.e., need not be the peak). Note also that here, the integrand *w* − *γ*(*x, y*) requires the signed values for *γ*(*x, y*) because the quantity *w* − *γ*(*x, y*) represents the true vertical distance from the path up to *w*:

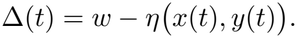

If η(*x, y*) is negative, then Δ(*t*) becomes larger, which correctly reflects that the path is farther below the threshold *w*. As before, we can discretize the integral for computations as:

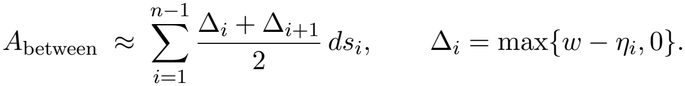

In our computations, the geodesic, the arc-length element and the integrand were all computed from the same fitted performance landscape. Paths are piecewise-linear in nutrient space, with each segment lifted onto the landscape, and we evaluated both integrals on each segment with eight-point Gauss–Legendre quadrature. Before computing costs, we rescaled the fitted landscape to [0, 1] using its minimum and maximum over the nutrient design (the convex hull of the observed diets, or the square [0, 10]^2^ for the simulated landscapes), so that *w* = 1 corresponds to the maximum of the landscape. The arc-length element *ds* was computed from the fitted landscape in the stated units of the trait.

Note that the sum of the two areas *A*_below_ and *A*_between_ defines the total vertical area *A*_total_ between the baseline and the threshold *w*:

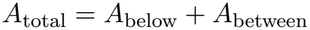

When we know which trait organisms aim to maximize when self-selecting diets, we can estimate the *real* nutritional costs of potentially feeding in imbalanced diets by estimating the *A*_*between*_ of the nutritional geodesic connecting the self-selected diet mixture that maximizes the preferred trait (i.e., *d*_*max*_) with another diet *d*_1_, over the landscape of trait *i* that is maximized. This information is not always available, however, we might want to infer which trait is more likely to be maximized given a pool of traits *k* = *i, j*…, *n*. To do this, we propose the use of *trait-relative* nutritional costs (Figure 1b). Trait-relative nutritional costs can be estimated as following. Let us assume we have two traits *i, j* with their respective performance landscapes and diets which maximize each individually, 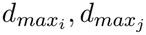. We can then estimate the nutritional geodesics 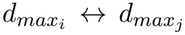 onto the performance landscapes for (*i*) *and* (*j*) as to obtain costs *C*_*i,j*,(*i*)_ and *C*_*i,j*,(*j*)_, respectively. Since estimates are done both in the landscape of trait *i* and trait *j*, we then standardize the trait-relative costs by dividing each cost by the mean value of the trait whose landscape was used (i.e., trait *i* for *C*_*i,j*,(*i*)_ and trait *j* for *C*_*i,j*,(*j*)_). This prevents cost estimates from being differentially scaled based on the values of *i* and *j*. Note that this standardization is not required when estimating costs, as this estimate is done over the same performance landscape. However, when costs are to be compared between species, standardization is warranted to ensure that the curvature magnitude is comparable among species. One standardization that is common is scaling the nutrient axes and dividing by the mean the fitness trait to be compared. Because geodesics, their lengths and the metric-based costs depend on the units of the trait relative to those of the nutrient axes, the chosen scaling must be stated and applied consistently. Estimates are then comparable within a dataset analysed under one scaling. We conjecture that organisms should maximize traits for which this cost estimated is lowest, that is, *C*_*k,k*,(*k*)_, *k* = *i, j, i* ≠ *j* (Figure 1c).

## Data analysis

### Computations

All analyses and simulations were performed in the R statistical computing environment (`R version 4.5.0`) (R Core Team, 2025). Geodesics, path integrals and peak regions were computed in base R, and performance landscapes were visualised with `ggplot2` (version 3.5.2) (Wickham, 2016). To compute each nutritional geodesic, we represented the path as a piecewise-linear curve in nutrient space with fixed endpoints, lifted onto the fitted landscape, and minimised its discrete energy (half the integrated squared speed on the surface). For a quadratic landscape this energy can be computed exactly, and in the continuous limit its minimiser is a constant-speed solution of the geodesic equations above. We minimised the energy with the “L–BFGS–B” algorithm (Byrd et al., 1995) in `stats::optim()`, supplying its analytical gradient. Because more than one locally shortest path can connect two diets, we started from three initial paths (the straight line and two curves bowed to either side of it) and kept the solution with the lowest energy. We then refined the path by doubling the number of segments until its length (and, for cost estimates, both line integrals) changed by at most 10^−5^ times the length of the straight diet line lifted onto the landscape, up to a maximum of 4,096 segments. We checked the solutions against an independent boundary-value solution of the geodesic equations, obtained by collocation in SciPy (Virtanen et al., 2020). Across all 450 empirical paths, the maximum relative differences were 0.00047% for path length and 0.0104% for cost. All empirical paths converged and remained inside the nutrient design.

## Data validation

We first simulated 32 performance landscapes with randomly selected parameters (*a, b, c, d, e*) to compare nutritional geodesics and euclidean distances. This allowed us to estimate costs *C*_*xy*_ in simulated performance landscapes from both metrics. For validation using empirical data, we used Lee et al. (2008) landmark data on female *D. melanogaster* nutrition to illustrate the application of nutritional geodesics to estimate costs *C*_*xy*_ and trait-relative costs. Briefly, Lee et al. (2008) applied the GFN to obtain high-resolution maps of how protein-to-carbohydrate (PC) ratios affected lifespan, lifetime egg production, and reproductive rate (daily egg production). The authors conducted a further experiment to test the PC ratio that female *D. melanogaster* self-selected, and used the performance landscapes to ascertain which trait was most likely to be maximized with this self-selected choice. Female *D. melanogaster* was found to self-select PC ratios that maximize lifetime egg production as opposed to lifespan or reproductive rate (daily egg production) (Lee et al., 2008). Notably, Lee et al. (2008) dataset characterized both dietary self-selection and the high-resolution performance landscapes for each of the traits, offering the unique opportunity to use this dataset to estimate real and trait-relative costs using the proposed approach (see Lee et al., 2008, for more details).

To estimate nutritional costs, we first estimated the geodesic connecting *N* = 50 randomly selected points associated with the peak in performance landscape of lifetime egg production and the peaks for lifespan and reproductive rate. This geodesic was calculated onto the underlying performance landscape estimated for lifetime egg production (i.e., the trait for which self-selected diet is maximized). We then calculated the area *A*_*between*_ between the geodesic and the threshold *w* representing the maximum expression of lifetime egg production as a proxy of nutritional costs (*C*_*xy*_). We then validated our approach in second, independent dataset from the Queensland fruit fly *Bactrocera tryoni* published in Fanson et al. (2009) using the same approach as above except for an *N* = 25. For *B. tryoni*, we estimated costs of landscapes for which the trait was divided by the mean to control for the more than 10-fold differences in scale amongst the traits. For *D. melanogaster*, traits were analysed in their original units. In both datasets, the nutrient axes were standardised to zero mean and unit variance (*D. melanogaster* : fixed dietary concentrations; *B. tryoni* : cumulative intake over the recorded lifespan). Dividing a trait by a constant does not change the shape of its performance landscape, but it does change the slope of the landscape relative to the nutrient axes, and hence the geodesics, their lengths and the metric-based costs. Cost estimates are therefore comparable within each dataset, and comparisons between species should be read qualitatively.

To estimate trait-relative costs, we used a similar approach, but calculated costs of all pairwise combinations of traits and their respective performance landscapes, resulting in a 3x3 matrix of trait-relative costs (see Table 1). Each value of this matrix was standardized by dividing it by the mean trait expression of the underlying landscape. For example, when calculating the costs of lifespan vs. reproductive rate over the landscape for lifespan, we divided the cost estimate by the average lifespan value of the dataset (for *B. tryoni*, the traits were already divided by their means, so no further division was needed). For completeness, we estimated trait-relative nutritional costs using both nutritional geodesics and euclidean distances for both species.

## Results

### Nutritional geodesics are longer paths with higher estimated costs of deviation

Nutritional geodesic distances differ from the Euclidean distance because geodesics are paths on performance landscapes. Nutritional geodesics on performance landscapes will be equal to or longer than Euclidean distances due to the additional “walk” that results from curved or sloped landscapes. Indeed, by simulating 32 performance landscapes with randomly selected parameters (*a, b, c, d, e*), we found that nutritional geodesics were on average longer than Euclidean distances (Average ± SE: Euclidean: 6.47 ± 0.407; Geodesic: 11.6 ± 1.39, Wilcox test: V = 528, p < 0.001, Figure 2). Next, we used line integrals to estimate the *A*_*between*_ to calculate the nutritional costs *C*_*xy*_ (see ‘Methods’ for definition). We found higher *A*_*between*_ values, showing higher nutritional costs *C*_*xy*_ when using nutritional geodesics as opposed to Euclidean distance (Average ± SE: Euclidean: 3.44 ± 0.345; Geodesic: 5.61 ± 0.596, Wilcox test: V = 521, p-value < 0.001). Thus, nutritional geodesics are longer and estimate higher (≈ 1.6-fold) nutritional costs of feeding in imbalanced diets than Euclidean distances. This highlights that properly estimating the shortest path between two diets accounting for the geometry of performance landscapes leads to more comprehensive estimates of nutritional costs of feeding in imbalanced diets.

### Nutritional geodesics are more relevant to estimate costs in curved landscapes

Next, we evaluated the conditions in which nutritional geodesics could provide geometry-aware estimates of nutritional costs given the geometry of the landscapes. For this, we simulated landscapes with varying degrees of curvature in one or two dimensions, both curved positively and negatively. We then used nutritional geodesics and euclidean distances to estimate nutritional costs of close or far away points (see Methods for details). We found that the divergence between geodesic and Euclidean distances depended strongly on both landscape curvature and the distance between endpoints in nutrient space (Figure 3a-b). Across all landscape types, comparisons involving nearby endpoints (“close points”) produced geodesic-to-Euclidean ratios close to 1, indicating that Euclidean distances approximate geodesic distances well over short nutritional displacements. However, larger endpoint separations (“far points”) generated substantially higher geodesic-to-Euclidean ratios as curvature magnitude increased, particularly for bowl- and dome-shaped landscapes. Dome-shaped landscapes are particularly common in nutritional ecology (e.g., Bunning et al., 2015; Fanson et al., 2009; Lee et al., 2008; Maklakov et al., 2008; Morimoto & Wigby, 2016; Rapkin et al., 2018).

**Figure 3:**
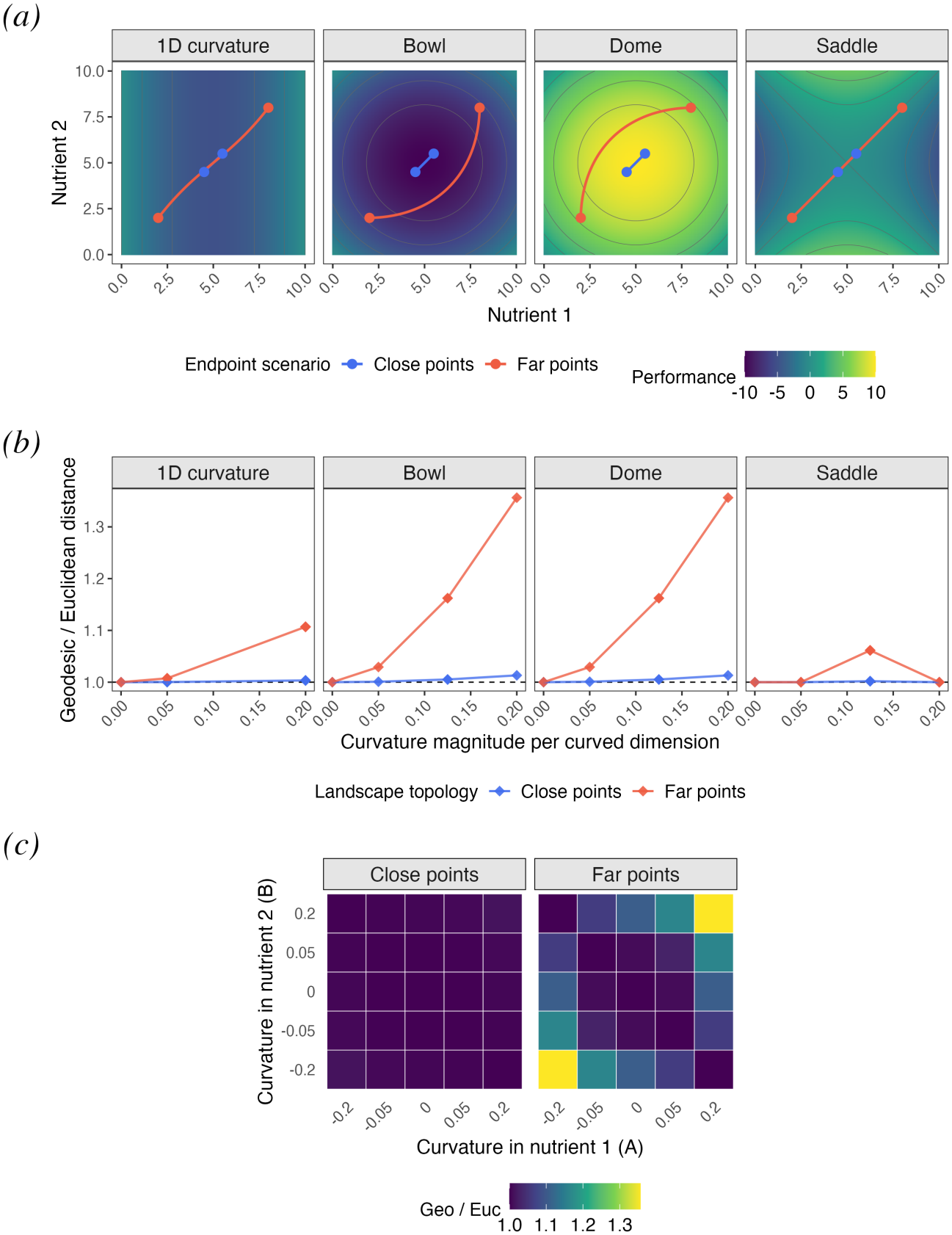
Sensitivity analysis of the divergence between geodesic and Euclidean distances across nutritional performance landscapes with different topological properties and curvature magnitudes. (a) example nutritional landscapes representing four topologies (1D curvature, bowl, dome, and saddle), showing the computed geodesics connecting nearby (“close points”, blue) and distant (“far points”, red) endpoint pairs in nutrient space. Colour gradients represent performance values across the nutritional landscape. (b) geodesic-to-Euclidean distance ratio as a function of curvature magnitude per curved dimension for each landscape topology. Ratios close to 1 indicate strong agreement between geodesic and Euclidean distances, whereas larger values indicate increasing geometric divergence caused by landscape curvature. (c) two-dimensional sensitivity surface showing the effect of simultaneous curvature in nutrient dimensions 1 (A) and 2 (B) on the geodesic-to-Euclidean ratio for close and far endpoint scenarios. Colours indicate the magnitude of the geodesic-to-Euclidean ratio, with warmer colours (yellow) representing stronger divergence between metrics. Error bars in (b) show the standard deviation across ten optimisation replicates with jittered initial paths; they are not visible because all replicates converged to the same path.

**Figure 4:**
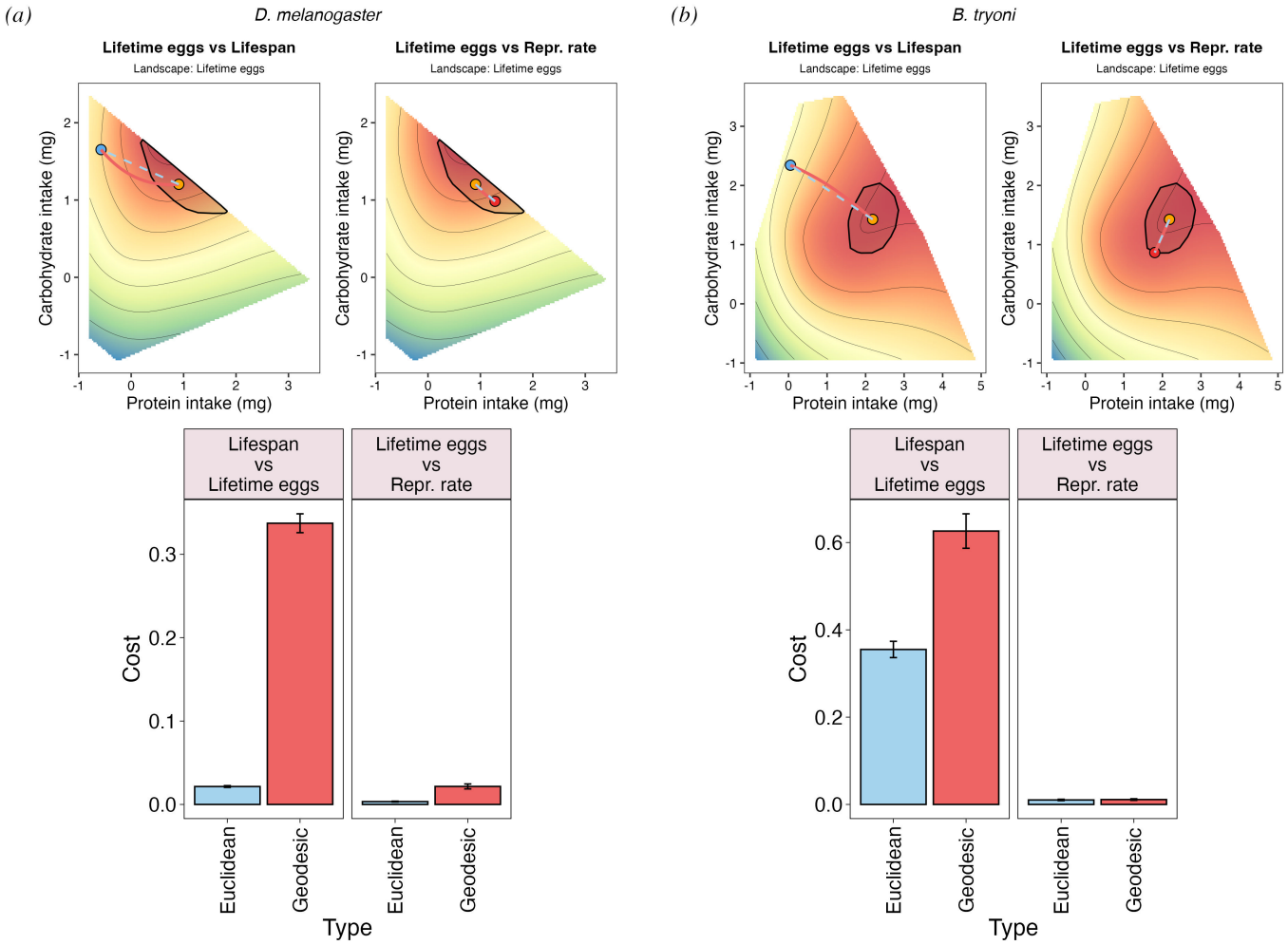
Estimates of absolute nutritional costs of feeding in diets that maximize lifetime egg production *vs* diets that maximize lifespan and reproductive rate in (a) *D. melanogaster* and (b) *B. tryoni*. Maps show the lifetime-egg landscape, its peak region (black outline) and the peak centroids, with the geodesic (red line) and the straight line (dashed blue) between centroids. Bars show mean cost ± SE estimated along the geodesics with the surface arc-length element (red) and along the same paths with the planar arc-length element (Euclidean, blue); costs for *D. melanogaster* were divided by mean lifetime egg production. All estimates of cost were done assuming the geometry of the performance landscape for lifetime egg production, which is the trait maximized in self-selected experiments (see Fanson et al., 2009; Lee et al., 2008, for details).

The two-dimensional curvature exploration further revealed that strong divergence between geodesic and Euclidean distances emerged primarily when curvature was simultaneously large across both nutrient dimensions. For nearby endpoints, ratios remained close to 1 across nearly the entire parameter space. However, for far endpoints, combinations of strong positive or negative curvature (≈ 0.20 per curved dimension) in both nutrient axes generated the largest departures from Euclidean geometry, with geodesic distances exceeding Euclidean distances by more than 30% in the most extreme cases (maximum ratio 1.36 for far points, compared with 1.01 for close points; Figure 3c). In the strongest bowl and dome, the shortest path between the far points bowed away from the central diagonal, which is a stationary but not the shortest path (Figure 3a). Thus, geodesics provide geometry-aware estimates of costs when points are farther away in curved landscapes.

### Nutritional geodesics captures costs associated with self-selection of diets that maximize one trait over others

Next, we used Lee et al. (2008) dataset to illustrate the application of nutritional geodesics to estimate absolute nutritional costs and trait-relative nutritional costs. The estimated absolute nutritional costs were higher when comparing lifetime egg production with lifespan than with reproductive rate (geodesic costs, mean ± SE: 0.34±0.011 and 0.022±0.003, respectively; Figure 4a). This is because the peak in lifetime egg production is closer to reproductive rate than it is from lifespan. Moreover, the geometry of the performance landscape for lifetime egg production suggests that the lifetime egg production drops sharply for diets richer in carbohydrate. Indeed, nutritional geodesics estimated costs which were ≈ 6.3 (reproductive rate) to ≈ 15.7 (lifespan) times higher than Euclidean estimates along the same paths (Lifespan: V = 1275, p-value < 0.001; Reproductive Rate: V = 1275, p-value < 0.001). Because the surface arc-length element is never smaller than its planar projection, the geodesic estimate is necessarily the larger of the two along a common path. The informative result is therefore the size of the difference, which was largest for the comparison with lifespan.

We then used the data from Fanson et al. (2009) to validate the generality of our approach in other datasets and species. The results were similar those presented in *D. melanogaster* : the estimated absolute nutritional costs were higher when comparing lifetime egg production with lifespan than with reproductive rate (geodesic costs, mean ± SE: 0.63 ± 0.039 and 0.011 ± 0.002, respectively; Figure 4b). As in *D. melanogaster*, the peak in lifetime egg production is closer to reproductive rate than it is from lifespan. Nutritional geodesics estimated costs which were ≈ 1.09 (reproductive rate) to ≈ 1.76 (lifespan) times higher than Euclidean estimates along the same paths (Lifespan: V = 325, p-value < 0.001; Reproductive Rate: V = 325, p-value < 0.001). Together, these results show that lifetime egg production declines more rapidly when females eat diets closer to the optimum diet for lifespan than reproductive rate. In other words, the “loss” of fitness incurred from feeding in imbalanced diets is greater for lifetime egg production when females eat diets maximising lifespan than reproductive rate. This is in line with almost complete ablation of reproduction in low PC ratio diets that maximise lifespan reported in these species (e.g., Fanson et al., 2009; Jensen et al., 2015; Lee et al., 2008; Morimoto et al., 2022b).

### Trait-relative costs could be used to infer traits that are optimised

Finally, we estimated the trait-relative nutritional costs by calculating *A*_*between*_ for all pairwise trait combinations over all three performance landscapes in both *D. melanogaster* and *B. tryoni*.

Nutritional geodesics once again provided overall higher estimates of nutritional costs than Euclidean distances, but the overall patterns were similar between the two metrics (Table 1). In both species, trait-relative costs were lowest when estimated over the performance landscape for lifetime egg production (average of the two pairwise geodesic costs: *D. melanogaster* 0.18; *B. tryoni* 0.32). The ordering of the other two landscapes differed between species (*D. melanogaster* : lifespan 0.27, reproductive rate 0.50; *B. tryoni* : reproductive rate 0.37, lifespan 0.91). As a result, from these trait-relative costs, and without knowing which trait females *D. melanogaster* or *B. tryoni* self-select diets to optimize, we would infer that lifetime egg production is the trait prioritised. This was demonstrated through experiments in both species (Fanson et al., 2009; Lee et al., 2008).

## Discussion

All living organisms must acquire nutrients to survive and reproduce. Thus, uncovering how organisms relate to their nutrition is essential in all areas of biological and biomedical sciences (Raubenheimer & Simpson, 2020; Raubenheimer & Simpson, 2016; Simpson & Raubenheimer, 2012; Speakman et al., 2023). When organisms feed in imbalanced diets or diets that maximize some traits over others, there are associated nutritional costs that have been allusive to properly quantify. We propose a novel application of geodesics in nutrition and developed an analytical method that can estimate real and trait-relative costs of feeding in imbalanced diets. This can be used to analyse empirical data and generate further insights into how organisms interact with their diet to realize fitness. We now need more GFN data for different traits, species, and contexts that will allow the analytical method proposed here to be tested in broader contexts.

We formalized the use of geodesics to estimate the shortest distance between two diets in nutrient space and highlighted the configurations of landscape geometry and distance between points where the use of nutritional geodesics can be most effective. We then showed how this can be used to estimate real and trait-relative nutritional costs when organisms feed in different diets. We validated our approach across two independent datasets from two landmark papers in nutritional ecology (Fanson et al., 2009; Lee et al., 2008) with consistent results. We argued that absolute nutritional costs estimate the loss in trait expression that would be experienced if organisms fed on a different diet, while trait-relative nutritional costs could provide a way to infer from incomplete data which trait among many is more likely to be preferred and optimized. While geodesics have been used in biology (e.g., Gimenez, 2019), its application in nutrition research is novel. Historically, previous work in the field has attempted to quantify distance between diets using Euclidean distances. For instance, Parks (1982) represented diet mixtures as vectors which allowed him to calculate distances using Euclidean distance for *n* dimensional mixtures. The works of Raubenheimer and Simpson (1993) and Simpson and Raubenheimer (1997) and Cheng et al. (2008) also estimated diet distances assuming Euclidean distances, deriving rules of animal compromise for when animals feed in imbalanced vs balanced diets. Moreover, the use of Thales’ theorem was proposed as a way to estimate such rules of dietary compromise (Morimoto, 2023), thereby assuming Euclidean distances.

Using Euclidean distance makes sense when we lack information about the geometry of the performance landscapes of the traits of the focal species of investigation (e.g., Behmer et al., 2002; Lee et al., 2002; Selva et al., 2025; Stabler et al., 2021). This is equivalent to a “null hypothesis”. However, when performance landscapes are known, which is progressively more common as GFN becomes more widely used, it is paramount to use this information when estimating diet distances. This is particularly relevant for performance landscapes with non-linear effects of nutrients, which are common (e.g., Broeckx et al., 2025; Bunning et al., 2015; Chandler et al., 1967; Fanson et al., 2012, 2009; Lee et al., 2008; Maklakov et al., 2008; Morimoto & Wigby, 2016; Pascacio-Villafán et al., 2022; Ponton et al., 2020; Rapkin et al., 2018; Simpson et al., 2004, and others). In these instances, nutritional geodesics represent a geometric-infroemd way to estimate the shortest path between two diets while considering how the trait responds to different diet mixtures.

The added benefit of estimating nutritional geodesics is the ability to estimate absolute and trait-relative nutritional costs from the curved landscapes produced by the GFN. Using *D. melanogaster* data, we showed that absolute nutritional costs can be estimated by comparing the expected loss of a preferred trait (lifetime egg production) if flies were to feed on diets that maximized other traits (lifespan or reproductive rate). We also calculated trait-relative nutritional costs and conjectured that organisms should self-select diets that maximize a trait which has the lowest trait-relative costs among all other traits. While this approach can generate hypothesis for further tests, it also carries assumptions and, therefore, limitations. First, this assumes that, for a given set of traits *k* that are studied, at least one of these *k* traits is the one that is maximized. In the *D. melanogaster* dataset, this appears to be the case, as flies self-select diets that appear to maximize lifetime egg production. Better open data practices among GFN users will allow conjectures such as this to be more widely tested (Morimoto, 2024; Morimoto & Lihoreau, 2020). Second, this implies that every trait *k* has a unique diet mixture which maximizes it, and if there are multiple traits maximized by the same diet mixture, we have measured the correct one. For example, we assume that there is no other latent trait that *D. melanogaster* are self-selecting diets to maximize which require the same diet mixture as lifetime egg production, or that if there are other such latent traits, flies are self-selecting to maximize lifetime egg production (the “focal trait”). As we cannot measure all traits and their performance landscapes, this limitation is likely to be ever present. More efficient experimental designs that decrease human resource costs could allow for more traits to be measured and mapped, thereby minimizing this limitation (Morimoto, 2022). Despite this, the application of the concept of trait-relative fitness in the *D. melanogaster* data provide supporting evidence of its potential usefulness.

A limitation of the present framework is that estimating geodesics requires solving systems of ordinary differential equations (ODEs) or equivalent optimisation problems, which can become computationally expensive and numerically unstable as landscape complexity and dimensionality increase. In highly curved or irregular surfaces, numerical integration may converge slowly, become sensitive to initial conditions, or fail to identify globally optimal trajectories, particularly when landscapes contain sharp local curvature, discontinuities, or poorly sampled regions (Press, 2007). These challenges are not unique to nutritional ecology and are common in applications of differential geometry and manifold learning across biology, physics, and machine learning (e.g., Crane et al., 2013a; Do Carmo, 2016). Discretization can help but geodesics estimated from discretized empirical landscapes are also influenced by interpolation methods and surface smoothness assumptions, which may affect local curvature estimates and therefore inferred path structure (Crane et al., 2020; Peyré et al., 2010). Alternative computational approaches may help alleviate some of these limitations. For example, graph-theoretic shortest-path algorithms operating on discretized meshes or triangulated surfaces can provide efficient approximations of geodesic trajectories in complex landscapes (Kimmel & Sethian, 1998; Sethian, 1996; Sharp & Crane, 2020). Likewise, energy minimization methods (as used here, which are efficient for quadratic landscapes in two dimensions), fast marching algorithms, or heat-method approximations may offer scalable solutions for high-dimensional nutritional manifolds (Crane et al., 2013b). Because more than one locally shortest path can connect two diets, as in the symmetric bowl and dome of our sensitivity analysis, we recommend computing geodesics from several initial paths. Future developments integrating these computational approaches with nutritional geometry can substantially improve the scalability, robustness, and applicability of geometry-based analyses of complex performance landscapes.

## Conclusion

Historically, performance landscapes have primarily been interpreted through their peaks and valleys, with little attention to underlying geometric and topological structure. However, performance landscapes also encode geometric information that determines accessibility, navigability, and the accumulation of costs across transitions between diets. Thus, performance landscapes can provide information about how organisms can move across them and the associated loss in fitness that these movement incur. Methods for computing curves between two points in a landscape are therefore valuable and estimating costs is essential to quantify such constraints and penalties associated with movement. Our work incorporates performance landscape geometry into calculations of nutritional costs, thereby providing a framework for quantifying accessibility, constraints, and transition costs in complex nutritional environments. Multidimensional landscapes akin to performance landscapes have been adopted in multiple areas of biology and biomedical sciences, making the geodesic method presented here widely applicable (e.g., Freschlin et al., 2022; Mehra & Hintze, 2025; Sandhu et al., 2025). Overall, nutritional geodesics add a new geometric dimension to nutritional ecology by quantifying the costs associated with constraints and movement through nutritional space across performance landscapes of varying curvatures.

## Declarations

### Authors’ contributions

JM led the conceptualization of the work, the computations, the simulations and data analysis, and the writing of the original and revised manuscripts. JM also created all figures and tables. PC supported the conceptualization of the work and the writing and revision of the manuscript.

### Data and code availability

Data for Lee et al. (2008) and Fanson et al. (2009) are available in Dryad: https://doi.org/10.5061/dryad.tp7519s and, along with the code, in the GitHub repository: https://github.com/jmor2753/GFN_geodesic.git. The repository also contains the revised code that reproduces all figures and tables.

## Acknowledgements

JM is supported by the Gordon and Betty Moore Foundation (GBMF13114) and the BBSRC (BB/V015249/1). PC is supported by a Schleswig-Holstein Landesprojekt (LPW21-E/1.2.2/179). The funders had no role in study design, data collection and analysis, decision to publish, or preparation of the manuscript. This research was supported in part by grants from the NSF (DMS-2235451) and Simons Foundation (MPS-NITMB-00005320) to the NSF-Simons National Institute for Theory and Mathematics in Biology (NITMB)

## Appendix I: Christoffel symbol calculations for *γ*(*x, y*)

We consider a surface *P* defined by a height function:

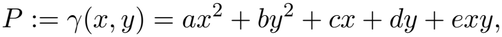

where *a, b, c, d, e* are real coefficients derived from a linear regression (see main text for details). The gradient ∇*γ*(*x, y*) is given by

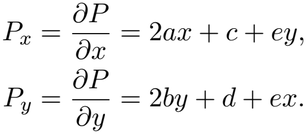

The metric on the surface induced by the Euclidean metric in ℝ^3^ is given by:

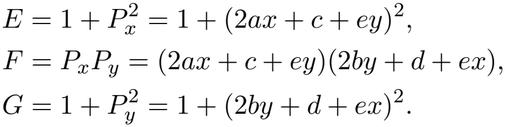

To calculate Christoffel symbols (see Do Carmo, 2016, p. 235, for instance), we also need to take derivatives of the metric components *E, F, G*, such that:

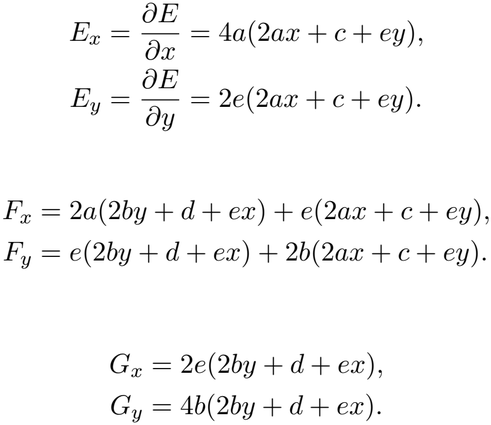

We can then expand the Christoffel symbols. Each symbol can be written as a fraction with a common denominator part *D*.

**Denominator *D*** The common denominator *D* for the Christoffel symbols is:

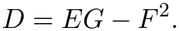

Substituting:

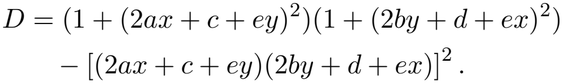

which simplifies to:

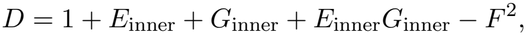

where:

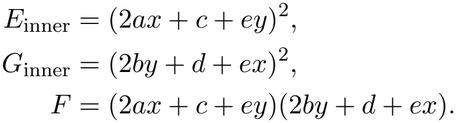

Following Do Carmo (2016, p. 235), each Christoffel symbol is a numerator divided by 2*D*:

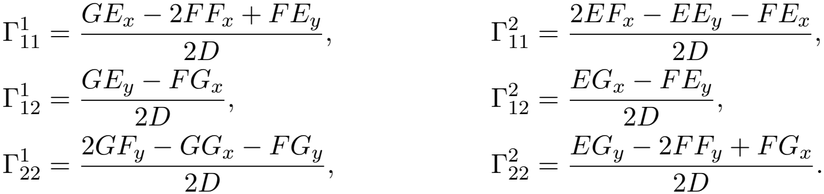

We now expand all numerators *N* in terms of the coefficients *a, b, c, d, e*:

**Numerator** 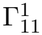

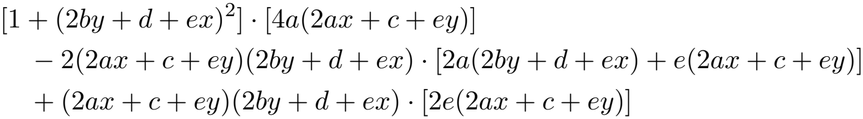

**Numerator** 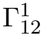

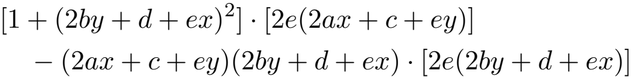

**Numerator** 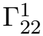

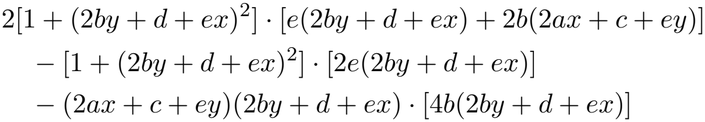

**Numerator** 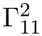

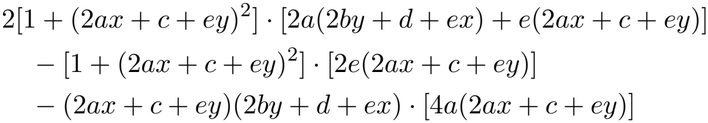

**Numerator** 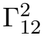

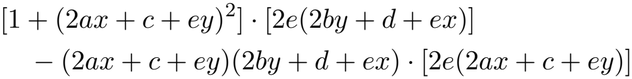

**Numerator** 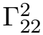

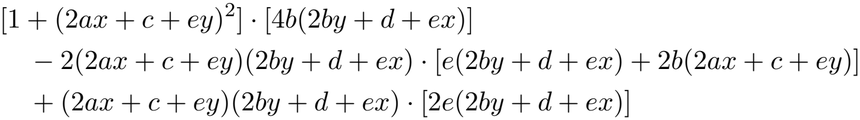

**Simplification** Since 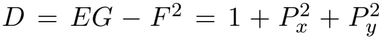, each numerator reduces to 2*D* times the product of one first derivative and one second derivative of *P*, with *P*_*xx*_ = 2*a, P*_*xy*_ = *e* and *P*_*yy*_ = 2*b*. The Christoffel symbols are therefore

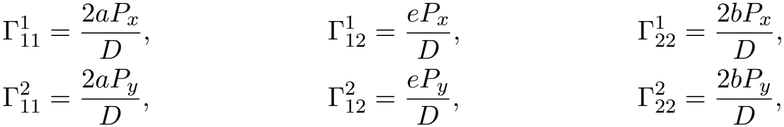

which is the compact form 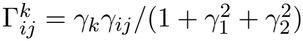 given in the main text. These expressions were checked symbolically.

