## Supplementary Material for "Nutritional geodesics and the costs of feeding in imbalanced diets"

### Appendix I: Christoffel symbol calculations for $\gamma(x, y)$

We consider a surface $P$ defined by a height function:

$$P := \gamma(x, y) = ax^2 + by^2 + cx + dy + exy,$$

where $a, b, c, d, e$ are real coefficients derived from a linear regression (see main text for details). The gradient $\nabla\gamma(x, y)$ is given by

$$\begin{aligned}
P_x &= \frac{\partial P}{\partial x} = 2ax + c + ey, \\
P_y &= \frac{\partial P}{\partial y} = 2by + d + ex.
\end{aligned}$$

The metric on the surface induced by the Euclidean metric in $\mathbb{R}^3$ is given by:

$$\begin{aligned}
E &= 1 + P_x^2 = 1 + (2ax + c + ey)^2, \\
F &= P_x P_y = (2ax + c + ey)(2by + d + ex), \\
G &= 1 + P_y^2 = 1 + (2by + d + ex)^2.
\end{aligned}$$

To calculate Christoffel symbols (see Do Carmo, 2016, p. 235, for instance), we also need to take derivatives of the metric components $E, F, G$, such that:

$$\begin{aligned}
E_x &= \frac{\partial E}{\partial x} = 4a(2ax + c + ey), \\
E_y &= \frac{\partial E}{\partial y} = 2e(2ax + c + ey).
\end{aligned}$$

$$\begin{aligned}
F_x &= 2a(2by + d + ex) + e(2ax + c + ey), \\
F_y &= e(2by + d + ex) + 2b(2ax + c + ey).
\end{aligned}$$

$$\begin{aligned}
G_x &= 2e(2by + d + ex), \\
G_y &= 4b(2by + d + ex).
\end{aligned}$$

We can then expand the Christoffel symbols. Each symbol can be written as a fraction with a common denominator part $D$.

**Denominator $D$** The common denominator $D$ for the Christoffel symbols is:

$$D = EG - F^2.$$

Substituting:

$$\begin{aligned}
D &= (1 + (2ax + c + ey)^2)(1 + (2by + d + ex)^2) \\
&\quad - \left[(2ax + c + ey)(2by + d + ex)\right]^2.
\end{aligned}$$

which simplifies to:

$$D = 1 + E_{\text{inner}} + G_{\text{inner}} + E_{\text{inner}}G_{\text{inner}} - F^2,$$

where:

$$
\begin{aligned}
E_{\text{inner}} &= (2ax + c + ey)^2, \\
G_{\text{inner}} &= (2by + d + ex)^2, \\
F &= (2ax + c + ey)(2by + d + ex).
\end{aligned}
$$

Following Do Carmo (2016, p. 235), each Christoffel symbol is a numerator divided by $2D$:

$$
\begin{aligned}
\Gamma_{11}^1 &= \frac{GE_x - 2FF_x + FE_y}{2D}, & \Gamma_{11}^2 &= \frac{2EF_x - EE_y - FE_x}{2D}, \\
\Gamma_{12}^1 &= \frac{GE_y - FG_x}{2D}, & \Gamma_{12}^2 &= \frac{EG_x - FE_y}{2D}, \\
\Gamma_{22}^1 &= \frac{2GF_y - GG_x - FG_y}{2D}, & \Gamma_{22}^2 &= \frac{EG_y - 2FF_y + FG_x}{2D}.
\end{aligned}
$$

We now expand all numerators $N$ in terms of the coefficients $a, b, c, d, e$:

##### Numerator $\Gamma_{11}^1$

$$
\begin{aligned}
&[1 + (2by + d + ex)^2] \cdot [4a(2ax + c + ey)] \\
&\quad - 2(2ax + c + ey)(2by + d + ex) \cdot [2a(2by + d + ex) + e(2ax + c + ey)] \\
&\quad + (2ax + c + ey)(2by + d + ex) \cdot [2e(2ax + c + ey)]
\end{aligned}
$$

##### Numerator $\Gamma_{12}^1$

$$
\begin{aligned}
&[1 + (2by + d + ex)^2] \cdot [2e(2ax + c + ey)] \\
&\quad - (2ax + c + ey)(2by + d + ex) \cdot [2e(2by + d + ex)]
\end{aligned}
$$

##### Numerator $\Gamma_{22}^1$

$$
\begin{aligned}
&2[1 + (2by + d + ex)^2] \cdot [e(2by + d + ex) + 2b(2ax + c + ey)] \\
&\quad - [1 + (2by + d + ex)^2] \cdot [2e(2by + d + ex)] \\
&\quad - (2ax + c + ey)(2by + d + ex) \cdot [4b(2by + d + ex)]
\end{aligned}
$$

##### Numerator $\Gamma_{11}^2$

$$
\begin{aligned}
&2[1 + (2ax + c + ey)^2] \cdot [2a(2by + d + ex) + e(2ax + c + ey)] \\
&\quad - [1 + (2ax + c + ey)^2] \cdot [2e(2ax + c + ey)] \\
&\quad - (2ax + c + ey)(2by + d + ex) \cdot [4a(2ax + c + ey)]
\end{aligned}
$$

##### Numerator $\Gamma_{12}^2$

$$
\begin{aligned}
&[1 + (2ax + c + ey)^2] \cdot [2e(2by + d + ex)] \\
&\quad - (2ax + c + ey)(2by + d + ex) \cdot [2e(2ax + c + ey)]
\end{aligned}
$$

##### Numerator $\Gamma_{22}^2$

$$
\begin{aligned}
&[1 + (2ax + c + ey)^2] \cdot [4b(2by + d + ex)] \\
&\quad - 2(2ax + c + ey)(2by + d + ex) \cdot [e(2by + d + ex) + 2b(2ax + c + ey)] \\
&\quad + (2ax + c + ey)(2by + d + ex) \cdot [2e(2by + d + ex)]
\end{aligned}
$$

**Simplification** Since $D = EG - F^2 = 1 + P_x^2 + P_y^2$, each numerator reduces to $2D$ times the product of one first derivative and one second derivative of $P$, with $P_{xx} = 2a$, $P_{xy} = e$ and $P_{yy} = 2b$. The Christoffel symbols are therefore

$$
\begin{aligned}
\Gamma_{11}^1 &= \frac{2aP_x}{D}, & \Gamma_{12}^1 &= \frac{eP_x}{D}, & \Gamma_{22}^1 &= \frac{2bP_x}{D}, \\
\Gamma_{11}^2 &= \frac{2aP_y}{D}, & \Gamma_{12}^2 &= \frac{eP_y}{D}, & \Gamma_{22}^2 &= \frac{2bP_y}{D},
\end{aligned}
$$

which is the compact form $\Gamma_{ij}^k = \gamma_k \gamma_{ij} / (1 + \gamma_1^2 + \gamma_2^2)$ given in the main text. These expressions were checked symbolically.
